# Modulation of astrocytic FERMT2 modifies resilience to stress, prevents astrocytic atrophy, and contributes to beneficial effects of physical exercise

**DOI:** 10.64898/2026.12.03.771093

**Authors:** Xing-Ying Ren, Gen-Cheng Yu, Hong Rao, Meng-Yao Wang, Jing Guo, Wen-Jing Ren, Peter Illes, Alexei Verkhratsky, Yong Tang, Si-Si Lin

**Affiliations:** International Joint Research Center on Purinergic Signaling School of Health and Rehabilitation, Chengdu University of Traditional Chinese Medicine, Chengdu, China; Rudolf Boehm Institute of Pharmacology and Toxicology, University of Leipzig, Leipzig, Germany; Faculty of Biology, Medicine and Health, The University of Manchester, Manchester; International Innovation Centre, Chongqing College of Traditional Chinese Medicine, Chongqing, China

**Author notes:** Corresponding authors: Si-Si Lin; Yong Tang; Alexei Verkhratsky.

**Keywords:** astrocytes, chronic stress, depressive behaviors, physical exercise, FERMT2, astrocytic atrophy

## Abstract

Chronic stress is associated with structural atrophy of astrocytes in the brain regions involved in emotional regulation, although the molecular mechanisms underlying astrocyte remodeling and its response to exercise remain unclear. FERM Domain Containing Kindlin 2 (FERMT2) is an adhesion-associated protein contributing to cellular structural plasticity, albeit its role in stress-induced astrocytic remodeling and recovery has not been established. Here we demonstrated that running prevented both stress-induced depressive-like behaviors and atrophy of astrocytes in the medial prefrontal cortex (mPFC). Chronic stress also reduced *Fermt2* expression and decreased FERMT2-associated colocalization with astrocytic soma and branches, whereas running precluded these changes. Knockdown of *Fermt2* in mPFC astrocytes induced depressive-like behaviors and alleviated beneficial effects of running. Overexpression of *Fermt2* in mPFC astrocytes obviated selected stress-induced behavioral deficits and averted astrocytic atrophy. We concluded that FERMT2 mediates structural plasticity in mPFC astrocytes during chronic stress and running. Stress-induced FERMT2 reduction was accompanied by astrocyte atrophy, whereas running prevented FERMT2 decrease, astrocyte structure, and depressive behaviors.

## Introduction

Major depressive disorder (MDD), often associated with chronic stress, is a common and disabling mental disorder that imposes a heavy burden on both individuals and society (Park & Zarate, 2019). Although medication and psychotherapy are widely employed, a significant proportion of patients show resistance to the treatment or only partial improvement (Rush et al, 2006). Consequently, physical exercise has generated increasing attention as a nonpharmacological intervention. Clinical and preclinical studies demonstrated that regular exercise can alleviate depressive symptoms and improve resilience to stress. However, the cellular mechanisms underlying the antidepressant effects of exercise remain incompletely understood (Heissel et al, 2023; Noetel et al, 2024).

Astrocytes are fundamental elements of neural circuitry contributing to regulation of neuronal excitability, synaptic transmission, and synaptic plasticity (Verkhratsky et al, 2025; Verkhratsky & Nedergaard, 2018); astrocytes are deeply involved in pathophysiology of all diseases of the central nervous system, including neuropsychiatric disorders (Verkhratsky et al, 2026; Verkhratsky et al, 2016); moreover through multiple homeostatic pathways astrocytes regulate cognitive reserve and resilience to environmental insults (Verkhratsky & Zorec, 2024). Astrocytes regulate bioavailability of major neurotransmitters and neuromodulators (such as glutamate, GABA, monoamines and D-serine), which are, to various degrees, implicated in pathogenesis of affective disorders (Duman et al, 2016; Hirschfeld, 2000; Moncrieff et al, 2023; Sanacora et al, 2012; Sempach et al, 2025). Stress-induced depression as well as MDD are associated with atrophy and asthenia of astrocytes in brain regions involved in emotional regulation, including medial prefrontal cortex and lateral habenula (Aten et al, 2023; Li et al, 2026; Lin et al, 2023; Verkhratsky et al, 2026; Xin et al, 2025). The mPFC in particular is highly sensitive to chronic stress and plays a crucial role in the regulation of emotional behaviors (Lu et al, 2022; Miguel-Hidalgo, 2022; Wellman et al, 2020).

Postmortem studies have repeatedly confirmed that patients with MDD exhibit reduced density of neuroglial cells and decreased expression of the glial fibrillary acidic protein (GFAP) in the prefrontal cortex (Banasr & Duman, 2008; Cotter et al, 2002; Ongür et al, 1998; Rajkowska & Stockmeier, 2013). In rodents, chronic unpredictable mild stress (CUMS) induces atrophy of astrocytes in the mPFC manifested by decrease in territorial domain processes complexity and leaflet volume fraction; these are paralleled by the development of depressive-like behaviors including anhedonia (Codeluppi et al, 2021; Lin et al, 2023; Lin et al, 2026; Tynan et al, 2013). Atrophy of astrocytes translates into decreased synaptic coverage and hence insufficient homeostatic support; in particular deficient glutamate clearance, insufficient supply of glutamine and D-serine, as well as impaired K^+^ buffering affect neurotransmission, plasticity and result in aberrant neuronal activity underlying depressive pathologies. Artificial ablation of astrocytes in mPFC, as well as suppression of astrocytic syncytial connectivity and glutamate uptake are sufficient to trigger depressive behaviors thus supporting the notion of depression as a primary astrocytopathy (Banasr & Duman, 2008; Cui et al, 2014; Sun et al, 2012; Verkhratsky et al, 2026).

Physical activity, a powerful life style modifier employed in non-pharmacological treatment of affective disorders, affects astrocytic structure and function. Running in particular was shown to reduce astrocytic atrophy, restore astrocytic markers, and boost astrocytic function in various pathologies, including depression (Augusto-Oliveira & Verkhratsky, 2021; Huang et al, 2022; Li et al, 2021; Li et al, 2024; Rodriguez et al, 2013). Thus, astrocyte structural plasticity contributes to the brain’s response to exercise. However, the molecular regulatory mechanisms linking exercise to the restoration of astrocyte morphology remain unclear.

A systematic analysis of mouse astrocytes genome has identified a gene network associated with astrocyte size and structural complexity, highlighting in particular *Fermt2* and *Ezr*; encoding FERMT2 and ezrin respectively. Astrocyte-specific down-regulation of *Fermt2* and *Ezr* expression decreased the size and morphological complexity of astrocytes across different brain regions (Endo et al, 2022; Lin et al, 2026). Our previous studies (Lin et al, 2023; Lin et al, 2026) revealed association of ezrin expression, astrocyte structure and stress resilience, and hence here we focused on the role of FERMT2. FERMT2 is a focal adhesion protein (Orré et al, 2021), that binds to the cytoplasmic tail of β1 integrin and, acting in concert with talin, activates integrin signaling (Ma et al, 2008; Montanez et al, 2008). This susbeqeuntly couples the extracellular matrix to the actin cytoskeleton, making FERMT2 a core component of the cell adhesion complex (Moser et al, 2009) that is fundamental for cell morphological maintenance and plasticity (Harburger et al, 2009). In contrast to astrocyte-specific ezrin, FERMT2 is expressed on neurones, where it regulates axonal growth and synaptic plasticity through APP-dependent mechanisms (Eysert et al, 2021). *Fermt2* was also identified as a risk gene for Alzheimer’s disease (Chapuis et al, 2017; Sullivan et al, 2019).

In the present study, we found that chronic stress, triggering depressive-like behaviors, is associated with reduced FERMT2 expression in mPFC astrocytes. Physical exercise prevented development of both stress-induced depressive-like behaviors and astrocytic atrophy. Specific knockdown of *Fermt2* in mPFC astrocytes was sufficient to induce depressive-like behaviors, whereas *Fermt2* overexpression did not significantly affect behaviors. However, *Fermt2* overexpression reduced chronic-stress induced behavioral changes and prevented atrophic remodeling of astrocytes in mPFC. In contrast, *Fermt2* knockdown reduced beneficial effects of running on stress-induced depressive-like behaviors and structural atrophy of astrocytes. Thus FERMT2 together with ezrin represent molecular link between astrocytic morphology and behavioral outcome of stress and its modification with physical exercise.

## Methods

### Animals

Male C57BL/6J mice (8 weeks old, 22±2 g) were obtained from GemPharmatech Co., Ltd. (Chengdu, China; production license No. SCXK [Chuan] 2025-0034). Before the experiments, mice were acclimatized to the animal facility for 1 week under standard laboratory conditions, including a temperature of approximately 24°C, relative humidity of approximately 70%, and a 12-h light/12-h dark cycle. Food and water were available *ad libitum* unless otherwise specified for the behavioral or stress procedures. All animal procedures were performed in accordance with the institutional guidelines of Chengdu University of Traditional Chinese Medicine and were approved by the Institutional Animal Care and Use Committee of Chengdu University of Traditional Chinese Medicine (approval No. AM3520).

### Experimental design and grouping

Our study consisted of three experimental series designed to investigate the effects of role of astrocytic FERMT2 in stress-induced astrocyte morphological plasticity, stress-resilience, and effects of physical exercise in prevention of stress-induced behavioral deficits and astrocytic structure. The sample size was determined based on previous studies and pilot experiments. Group allocation was randomized. Behavioral testing, image acquisition, and image analysis were performed by experimenters blinded to group allocation.

In Experiment 1 (Figs.1, 2), mice were randomly assigned to Control, CUMS, or CUMS + exercise (CUMS+EX) groups, with six mice per group. Baseline behavioral tests were conducted before stereotaxic injection of the astrocyte targeted virus (AAV5-GfaABC1D-EGFP) into the mPFC. One week after surgery, mice in the CUMS and CUMS+EX groups were subjected to 4 weeks of CUMS, mice belong to CUMS+EX mice additionally received treadmill exercise. Subsequently, behavioral tests were performed and post-mortem brain tissue was collected.

Experiment 2 (Figs. 3, 4) consisted of two stages. First, the effect of manipulations with *Fermt2* expression on animal behaviors was assessed. Three experimental groups were set. The control group of 20 mice received injections of astrocyte-targeted EGFP (AAV5-GfaABC1D-EGFP) virus; the *Fermt2*-KD group (10 mice) received injections of AAV5-GfaABC1D-EGFP-5’miR-30a-shRNA(mFermt2)-3’miR-30a-WPREs); whereas *Fermt2*-OE group (10 mice) were injected with the AAV5-GfaABC1D-mFermt2-P2A-EGFP virus. Three weeks after injections (allowing full virus expression) animals were subjected to behavioral tests. Subsequently mice with stable behavioral performance were randomly selected into Control, CUMS, CUMS+KD, and CUMS+OE (6 mice per group), which were exposed to 4 weeks of CUMS with subsequent behavioral testing and post-mortem analysis, as shown on Fig. 3A.

In Experiment 3 (Figs. 5, 6), mice received the astrocyte-targeted EGFP virus (Control, CUMS, and CUMS+EX groups), and the *Fermt2* KD virus (CUMS+KD and CUMS+KD+EX groups), with six mice per group. After three weeks of viral expression, the all CUMS groups were subjected to 4 weeks of CUMS with or without physical exercise, followed by behavioral testing and post-mortem analysis.

### Viral vectors and stereotaxic injection

Mice were anesthetized with isoflurane (4-5% for induction; 1.5% for maintenance in 0.5 L/min O₂) and fixed in a stereotaxic frame (RWD Life Science, Shenzhen, China). The skull was exposed and leveled until the dorsoventral (DV) difference between bregma and lambda was <0.05 mm. Small craniotomies were drilled above the mPFC, and a glass micropipette (made with Sutter P-97 puller) connected to a microinjector (KDS LEGATO 130; RWD) was lowered to the following coordinates relative to bregma: anteroposterior (AP) +1.78 mm, mediolateral (ML) ±0.3 mm, DV -1.30 mm (González-Arias et al, 2023). A volume of 0.5 μL virus per hemisphere was infused at 0.025 μL/min. The pipette was left in place for 10 min to prevent backflow and then slowly withdrawn. The incision was sutured and mice were monitored until fully recovered. Three AAV vectors driven by the astrocyte-specific GfaABC1D promoter (BrainCase Biotechnology, Wuhan, China) were used: AAV5-GfaABC1D-EGFP (Cat. No. BC-0377/5), AAV5-GfaABC1D-EGFP-5′miR-30a-shRNA(mFermt2)-3′miR-30a-WPREs (Cat. No. 4496-5), and AAV5-GfaABC1D-mFermt2-P2A-EGFP (Cat. No. 4491-5), with titers of 5×10¹² vg/mL. Injection placement was verified in every animal by low-magnification imaging of EGFP fluorescence (Fig. 1C). The knockdown and overexpression efficiency was validated by immunofluorescence (Fig. 3D).

**Figure 1.**
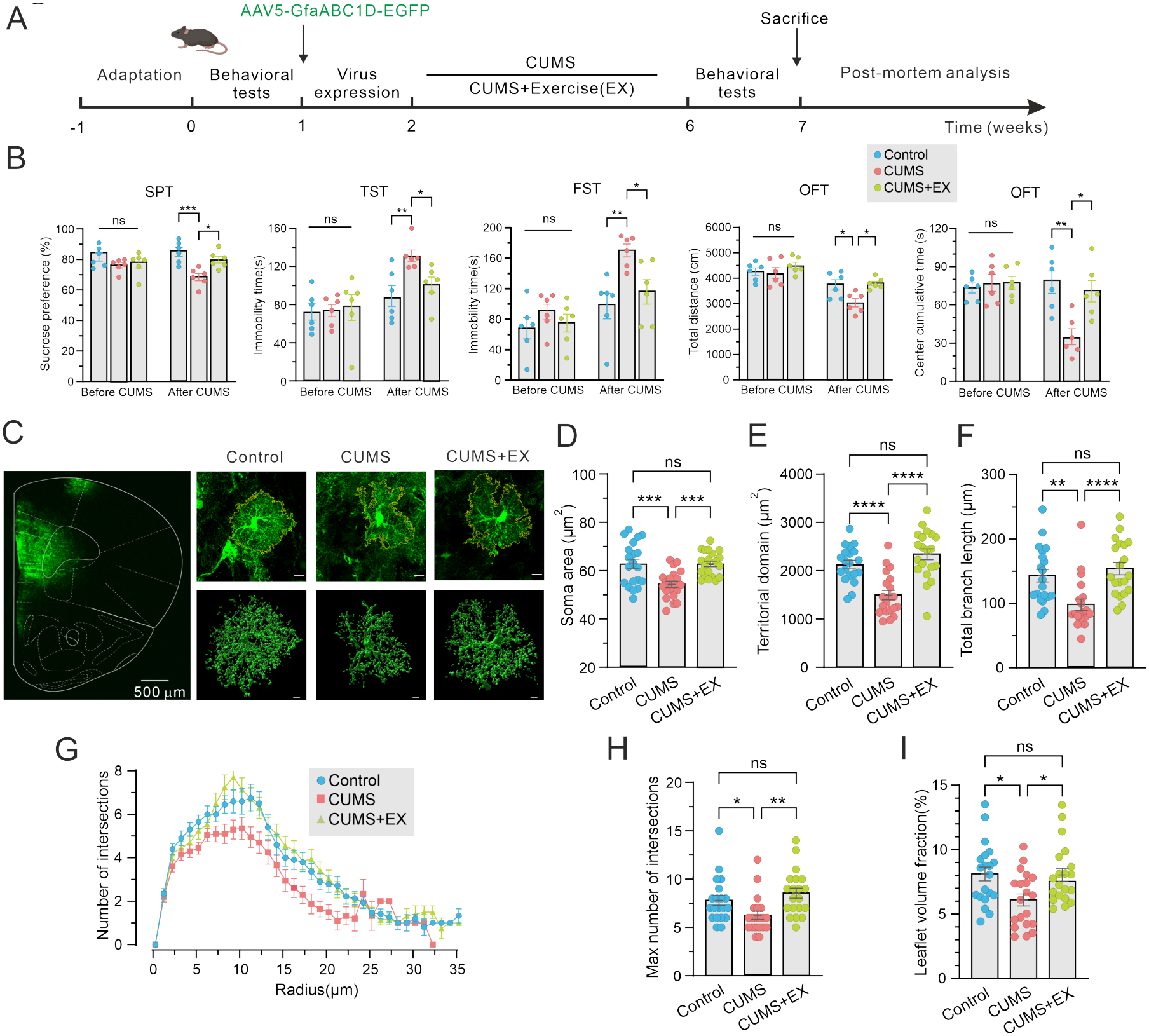
Running exercise ameliorates depressive-like behaviors and reverses mPFC astrocyte atrophy in CUMS mice. (A) Experimental timeline. (B) SPT, immobility time in the TST, immobility time in the FST, total distance in the OFT and cumulative center time in the OFT. (C) Representative images showing the viral injection map and EGFP-labeled mPFC astrocytes (2D images, upper panel, and 3D reconstructions, lower panel) in Control, CUMS, and CUMS+EX mice. (D) Soma area. (E) Territorial domain. (F) Total branch length. (G) Sholl analysis. (H) Maximum number of Sholl intersections. (I) Leaflet volume fraction. Data are presented as mean ± SEM. n=6 mice per group for behavioral tests; n=20 cells from at least 3 mice per group for morphological analyses. One-way ANOVA followed by Tukey’s multiple comparisons test was used for panels SPT, FST, OFT, territorial domain, soma area, volume fraction and total branch length. The Kruskal-Wallis test followed by Dunn’s multiple comparisons test was used for TST, Sholl analysis max number of intersections. Control, control mice; CUMS, chronic unpredictable mild stress; EX, running exercise. *P < 0.05, **P < 0.01, ***P < 0.001, ****P < 0.0001; ns, not significant.

### CUMS procedure

The CUMS model was established as previously described with minor modifications (Lin et al, 2023; Lin et al, 2025). Over 4 weeks, mice were exposed daily to two randomly scheduled stressors drawn from a pool of 13 stressors: restraint (2 h), tail suspension (5 min), swimming in ice-cold water (5 min, 4 °C), tail pinch (3 min), cage shaking (40/min for 10 min), foot shock (5 min, 1 mA), noise (4 h, 120 dB), water deprivation (12 h), food deprivation (12 h), cage tilt of 45° (12 h), wet bedding (12 h), crowded housing (12 h), and reversed light/dark cycle (24 h). The same stressor was never applied on consecutive days, and each stressor occurred with approximately equal weekly frequency to maximize unpredictability. Control mice were housed undisturbed in a separate room. To minimize the effects of stressors on behavioral tests, we skipped tail suspension and forced swimming in the last week of the CUMS procedure.

### Treadmill Running Exercise

Treadmill exercise (JD-PT; Shanghai Jide) was performed for 4 weeks, concurrent with CUMS. Mice in exercise groups underwent a 3-day adaptation period before formal training (Dong et al, 2024). On day 1, mice were placed on the treadmill for 10 min without running and then ran at 5 m/min for 15 min. On day 2, the speed was increased to 7 m/min for 30 min. On day 3, the speed was increased to 9 m/min for 45 min. During adaptation, a soft brush was used to gently encourage running when necessary. Formal exercise was performed at a fixed time each day at a 0° slope, 10 m/min for 60 min/day, 6 days/week, with 1 rest day per week, for 4 weeks. If a mouse showed fatigue or unstable gait, a soft brush was used to encourage running. If the mouse could not continue, it was removed for 5 min and then returned to the treadmill to ensure the total daily exercise duration was achieved. After exercise, mice were returned to their home cages with free access to food and water.

### Behavioral Tests

Depressive-like behaviors were evaluated using the sucrose preference test (SPT), open filed test (OFT), tail suspension test (TST) and forced swimming test (FST). Behavioral testing was conducted in a quiet behavioral testing room under soft and stable illumination. The interval between each test is about 24 hours. Mice were transferred to the testing room at least 1 h before testing for environmental acclimatization. Behavioral apparatuses were thoroughly cleaned with 75% ethanol between animals to minimize odor-related interference. Experimenters conducting behavioral tests were blinded to the experimental group assignments.

### Sucrose preference test

Mice were single-housed with two identical bottles for a 5-day adaptation (3 days of plain water, 2 days of 1% sucrose, with bottle positions exchanged every 12 h). After 24 h of food and water deprivation, mice received one bottle of 1% sucrose and one of plain water (∼30 mL each) for 12 h. Bottles were weighed, and sucrose preference (%) was calculated as sucrose intake / total fluid intake × 100%.

### Open field test

Mice were placed in the center of a white opaque arena (40 × 40 × 50 cm) and allowed to explore for 10 min. Locomotor tracks were recorded with EthoVision XT 16 (Noldus, Wageningen, Netherlands). Total distance traveled and time spent in the central zone (20 × 20 cm) were analyzed.

### Tail suspension test

Mice were suspended by the tail (1 cm from the tip) at a height of 20-25 cm above the floor, with acrylic dividers between animals, for 6 min. Immobility time in the last 4 min was scored. Immobility was defined as the absence of struggling with limbs passively hanging; mice that climbed along their tails were not included.

### Forced swim test

Mice were placed in a transparent cylinder (height 30 cm, diameter 20 cm) filled with water (24±1 °C) to a depth of 20 cm for 6 min. Immobility time in the last 4 min was scored. Immobility was defined as floating with only the minimal movements necessary to keep the head above water. Mice were dried with a towel and returned to their home cages immediately after the test.

### Immunofluorescence staining

After behavioral tests, mice were deeply anesthetized with 1% sodium pentobarbital (0.25 mL, i.p.) and transcardially perfused with phosphate-buffered saline (PBS) followed by 4% paraformaldehyde (PFA) in 0.1 M phosphate buffer. Brains were post-fixed in 4% PFA for 24 h at 4 °C and then cryoprotected in 20% and 30% sucrose solutions sequentially. Coronal sections (40 μm) containing the mPFC were cut on a freezing microtome (CM1950, Leica, Germany) and collected in serial order. Sections were stored in cryoprotectant at -20 °C until further use. Sections were thawed at room temperature for 30 min, rinsed in PBS (3 × 5 min), and blocked with 5% normal goat serum (Solarbio, SL038) containing 0.3% Triton X-100 (37 °C, 1 h). Sections were incubated with primary antibodies at 4 °C for 48 h: rabbit anti-Kindlin-2 (1:100; Proteintech, 11453-1-AP). After PBS washes (3 × 10 min), sections were incubated with Alexa Fluor 647-conjugated goat anti-rabbit IgG (1:200; Thermo Fisher, A-21245) at 37 °C for 1 h in the dark, washed again (3 × 10 min), and placed back on coverslips with DAPI-containing antifade mounting medium (ProLong Gold, P36971; Thermo Fisher).

### Confocal Imaging

Brain slices were imaged on an Olympus FV3000 confocal microscope. A 1.25× overview image was first acquired to confirm injection placement. Individual astrocytes were then imaged with a 60× oil-immersion objective (2× digital zoom) in Z-stack mode (step size 0.37 μm), spanning the entire cell from the topmost process tip to the bottom of the soma. Laser power, gain, and offset were fixed for each channel across all groups and experiments. Image files were coded and randomized before analysis to ensure blinding.

### Three-dimensional reconstruction

For soma reconstruction, the largest soma diameter measured along the z-axis was used to determine the “Diameter of largest Sphere” parameter. The intensity threshold was adjusted to cover the soma while minimizing inclusion of adjacent processes. For process reconstruction, the diameter of the largest process was used to define the “Diameter of largest Sphere” parameter. The intensity threshold was adjusted to encompass the astrocytic processes. Surface objects with an area smaller than 2 μm² or those not belonging to the target astrocyte were excluded from the final reconstruction. For FERMT2 reconstruction, the diameter of the largest sphere for FERMT2 surface reconstruction was set to 1 μm. The surface–surface colocalization was calculated by a specific plugin of Imaris (Zhou et al, 2019).

### Astrocyte Morphological Analysis

Individual astrocytes in the mPFC were selected for morphological analysis. Astrocytic territorial domain, soma area, branch length, volume fraction and branch complexity were quantified by ImageJ and Imaris 10.1.0.

### Territorial domain

The entire territorial domain occupied by an individual astrocyte, including its visible processes, was outlined using the Wand Tool in ImageJ. The enclosed area was measured and defined as the astrocytic territorial domain.

### Soma area

The soma of each astrocyte was outlined based on the relatively thick perinuclear region using the Wand Tool in ImageJ. The enclosed area was measured and defined as the astrocytic soma area.

### Branch Length and Sholl Analysis

Three-dimensional reconstruction of individual astrocytes was performed using Imaris 10.1.0. The Filament module was used to reconstruct astrocytic processes. The reconstruction was performed using the “No Loops and No Spines” setting. The estimated largest soma diameter was set to 3 μm, and the seed-point thinnest diameter was set to 1 μm. Total branch length, mean branch length, and branch number were obtained from the reconstructed filament structures. Sholl analysis was performed with the soma center as the origin, using concentric spheres with an initial radius of 0 μm and a radial interval of 1 μm. The number of intersections at each radius and the maximum number of intersections were recorded as measures of astrocytic branch complexity.

### Volume fraction

After 3D reconstruction, soma volume, branch volume and total volume of single astrocytic data were collected. Volume fraction was estimated as (V_branch_-V_soma_)/total volume (Popov et al, 2021).

### Data analysis and statistics

All statistical analyses were performed by GraphPad Prism 10.0. All data were expressed as mean ± SEM of n observations, where n is the number of mice for behavioral tests or the number of cells for morphological analyses. All analysis was blinded. For comparisons involving more than two independent groups, one-way analysis of variance (ANOVA) followed by Tukey or Sidak or Dunnett post hoc multiple-comparison test was used for normally distributed data. For data that did not meet the assumptions of parametric analysis, the Kruskal–Wallis test followed by Dunn’s multiple-comparison test was used. For experiments involving repeated measurements over time, two-way ANOVA was used, followed by multiple comparisons. A two-tailed P value<0.05 was considered statistically significant. Statistical significance was indicated as follows: *P<0.05, **P<0.01, ***P<0.001, and ****P<0.0001; ns, not significant.

## Results

### Physical exercise prevents depressive-like behaviors and mPFC astrocyte atrophy in CUMS mice

To investigate the effects of running exercise on stress-associated behaviors and astrocytic structure, mice were subjected to CUMS with or without running a treatmill (CUMS and CUMS+EX groups as described in Method section). Behavioral tests were performed after the end of CUMS followed by post-mortem analysis of mPFC astrocytes labeled with astrocyte-targeted EGFP labeling (Fig. 1A). As shown in Fig. 1B, no significant differences were observed among the groups during baseline behavioral testing.

After the CUMS (Fig. 1B), the sucrose preference, reflecting the development of anhedonia, was 84.94 ± 2.90% in the Control group, 68.53 ± 2.38% in CUMS mice, and 79.93 ± 2.23% in the CUMS+EX group. In Control mice, the TST and FST immobility time was 89.00 ± 10.92 s and 97.33 ± 16.79 s, respectively; in CUMS mice, it was significantly prolonged at 131.17 ± 6.11 s and 170.17 ± 8.40 s, while in the CUMS+EX group, it was reduced compare to CUMS to 100.67 ± 8.17 s and 115.83 ± 16.07 s. In the OFT, the total distance traveled for Control mice was 3734.21 ± 203.37 cm; in CUMS mice it was significantly shorter as 3037.10 ± 162.28 cm, whereas in the CUMS+EX group, it was similar to Control at 3795.50 ± 87.30 cm. Cumulative center time spent in the center zone was 77.83 ± 8.77 s in Control mice, 34.98 ± 6.27 s in CUMS mice, and 70.75 ± 8.39 s in CUMS+EX mice.

Next, we examined whether these behavioral changes were accompanied by alterations in structure of mPFC astrocytes. Representative images and three-dimensional reconstructions revealed stress-induced astrocytic atrophy which was prevented by running (Fig. 1C - I). Quantitative analysis showed that the soma area was 62.72 ± 2.00 μm² in Control mice, 54.31 ± 1.30 μm² in CUMS mice, and 62.77 ± 1.15 μm² in CUMS+EX mice (Fig. 1D). Similarly, stress decreases astrocytic territorial domains from 2135.53 ± 81.94 μm² in Control mice to 1493.78 ± 97.11 μm² in CUMS mice; this decrease was again prevented by running (CUMS+EX 2340.23 ± 113.96 μm²) (Fig. 1E). Total branch length was 143.03 ± 9.81 μm in Control mice, 97.97 ± 8.83 μm in CUMS mice and 153.80 ± 9.40 μm in the CUMS+EX group further confirming preventive power of running (Fig. 1F). Sholl analysis revealed changes in the complexity of astrocytic arborisation: stress reduced, while running prevented such a reduction (Fig. 1G). Maximal number of intersections was 7.80 ± 0.53 in Control mice, 6.25 ± 0.43 in CUMS mice, and 8.55 ± 0.53 in CUMS+EX group (Fig. 1H). Finally, changes in the leaflet volume fraction showed similar pattern – reduction after stress and preservation in the running group: the volume fraction was 8.11 ± 0.54% in Control mice, 6.10 ± 0.47% in CUMS mice, and 8.04 ± 0.51% in the CUMS+EX group (Fig. 1I).

Together, these results suggest that CUMS triggers depressive-like behaviors associated with structural atrophy of astrocytes in mPFC; running however prevented both behavioral deficits and astrocytic structure.

### Running prevents stress induced reduction of astrocytic FERMT2

Expression of FERMT2 was quantified by specific immunofluorescence localization within the profiles of astrocytes labeled with EGFP. Three-dimensional reconstructions were used to reveal the spatial colocalization of FERMT2 with astrocytic soma and branches (Fig. 2A). Stress significantly reduced FERMT2 fluorescence intensity from 1984.20 ± 54.15 in the Control group, to 1658.57 ± 57.43 in CUMS mice; running however completely prevented such a decrease (FERMT2 fluorescence was 2060.67 ± 59.46 in CUMS + EX group). We further quantified the spatial distribution of FERMT2 signals with astrocytic soma and branches. The FERMT2-associated surface area at the soma was 322.10 ± 13.32 μm² in the Control group, 235.80 ± 20.57 μm² in CUMS mice, and 357.05 ± 20.32 μm² in the CUMS+EX group. Similarly, the FERMT2-associated surface area at the branches was 4535.05 ± 530.23 μm² in Control mice, 2890.35 ± 247.67 μm² in CUMS mice, and 4507.90 ± 403.01 μm² in the CUMS+EX group (Fig. 2B). Thus stress reduces astrocytic expression of FERMT2, associated with astrocytic atrophy, whereas running prevented both FERMT2 reduction and atrophic remodeling. Thus, FERMT2 contributes to astrocytic morphological plasticity.

**Figure 2.**
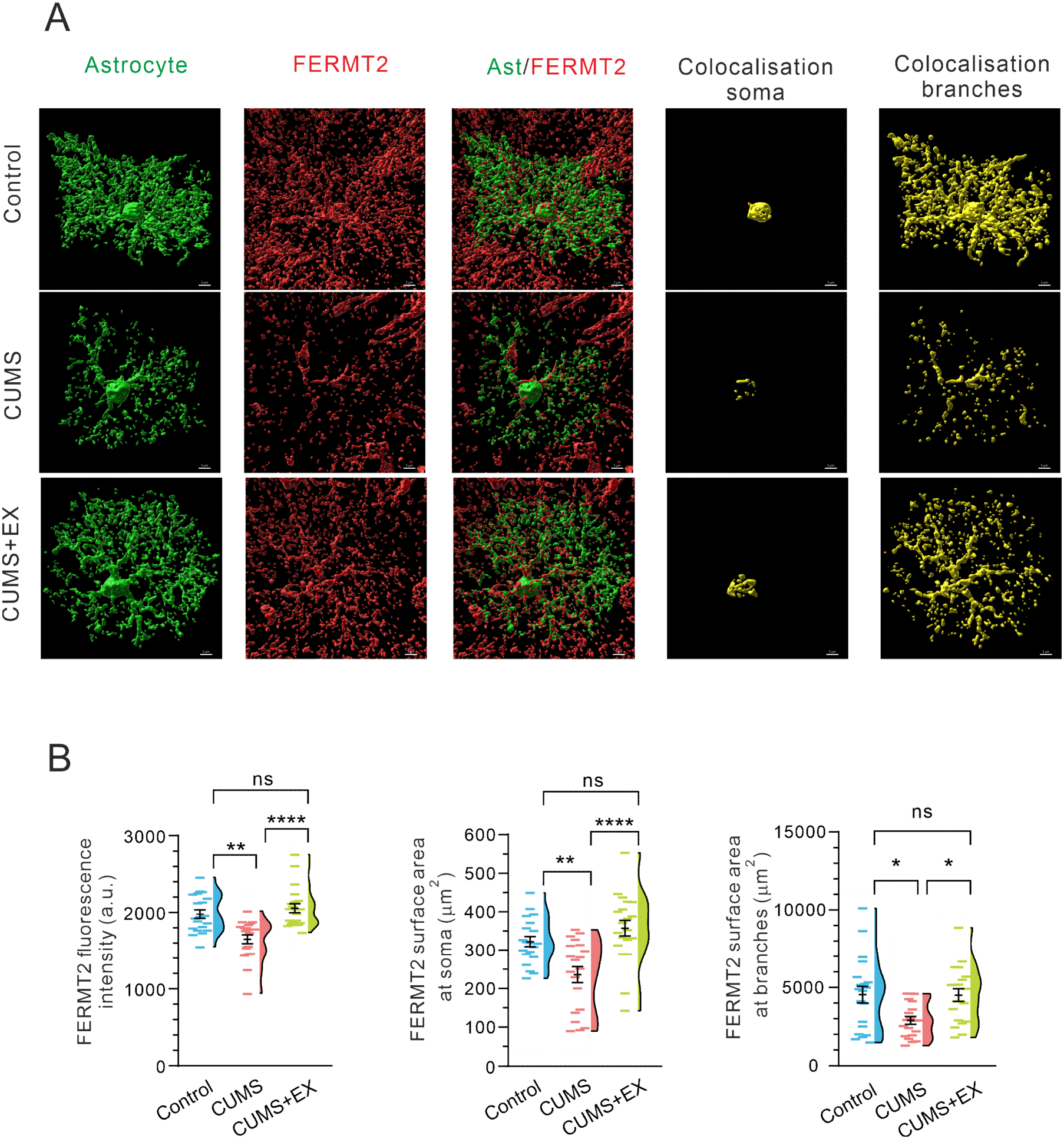
Running exercise restores FERMT2-associated signals in mPFC astrocytes. (A) Representative 3D reconstructed images showing EGFP-labeled astrocytes (green), FERMT2 immunofluorescence (red), merged signals, and the spatial colocalization of FERMT2 with astrocytic soma and branches (yellow) in Control, CUMS, and CUMS+EX mice. (B) Quantification of FERMT2 fluorescence intensity, quantification of FERMT2-associated surface area at the astrocytic soma, quantification of FERMT2-associated surface area at astrocytic branches. Data are presented as mean ± SEM. n=20 cells from at least 3 mice per group. The Kruskal-Wallis test followed by Dunn’s multiple comparisons test was used for fluorescence intensity. One-way ANOVA followed by Tukey’s multiple comparisons test was used for FERMT2 surface at soma and branch. *P < 0.05, **P < 0.01, ***P < 0.001, ****P < 0.0001; ns, not significant.

### Manipulating Fermt2 expression translates into behavioral changes

Previous studies (Endo et al, 2022) demonstrated that suppression of astrocytic expression of FERMT2 leads to structural atrophy. Hence, we were curious to know whether manipulation with FERMT2 expression in mPFC astrocytes can affect mice behaviors with or without subjecting them to chronic stress. We manipulated *Fermt2* expression in astrocytes by injecting mPFC with AAV vectors expressing a control construct, *Fermt2*-targeting shRNA, or *Fermt2* overexpression construct; subsequently the mice were subjected chronic stress, behavioral testing and post-mortem morphological analysis as shown in Fig. 3A. The efficacy of *Fermt2* knockdown or overexpression was ascertained by colocalization of immunostaining of mPFC with anti-FERMT2 with EGFP signal from labeled astrocytes (Fig. 3D).

Down-regulation of FERMT2 on its own resulted in development of depressive-like behaviors (Fig. 3B). After *Fermt2* manipulation, the sucrose preference was 78.57 ± 1.66% in Control mice, 69.04 ± 1.77% in *Fermt2*-KD mice, and 79.35 ± 1.34% in *Fermt2*-OE mice; KD mice showed lower sucrose preference than both Control and OE mice, together with a decline from their pre-injection level (79.18 ± 1.21% to 69.04 ± 1.77%). In the TST, immobility time was 105.70 ± 3.31 s in Control, 112.50 ± 8.23 s in *Fermt2*-KD, and 83.20 ± 7.22 s in *Fermt2*-OE mice; KD mice demonstrated prolongation of immobility from the pre-injection level (90.30 ± 3.21 s to 112.50 ± 8.23 s). In the FST, immobility time was 114.00 ± 5.16 s in Control, 142.30 ± 9.01 s in *Fermt2*-KD, and 122.30 ± 4.23 s in *Fermt2*-OE mice after virus injection; KD mice were immobile for longer than Controls, with an increase relative to the pre-injection level (112.20 ± 8.77 s to 142.30 ± 9.01 s). In the OFT, the total distance traveled was 4217.55 ± 134.23 cm in Control, 3463.36 ± 179.53 cm in *Fermt2*-KD, and 4165.69 ± 190.21 cm in *Fermt2*-OE mice; KD mice traveled a significantly shorter distance than both Control and OE mice, accompanied by a marked reduction from the pre-injection level (4668.94 ± 158.00 cm to 3463.36 ± 179.53 cm). Cumulative center time spent in the center zone was 82.19 ± 13.78 s Control, 49.95 ± 7.01 s in *Fermt2*-KD, and 84.01 ± 9.57 s in *Fermt2*-OE mice; KD mice spent less time in the center than Control and OE mice and showed a significant decrease from the pre-injection level (88.35 ± 7.88 s to 49.95 ± 7.01 s). At the same time *Fermt2* overexpression did not affect animal’s behaviors.

Chronic stress induced depressive-like behaviors in both naive mice (CUMS) and mice with *Fermt2* knockdown (Fig. 3C). In CUMS mice sucrose preference was 71.40 ± 3.38%, which did not differ much from CUMS+KD mice, in which sucrose preference was 64.60 ± 5.77%. TST immobility was 117.00 ± 4.61 s in CUMS+KD mice versus 130.17 ± 6.57 s in CUMS mice, and FST immobility was 152.83 ± 11.31 s versus 163.29 ± 9.81 s. OFT total distance (2847.33 ± 169.52 cm versus 3226.61 ± 120.85 cm) and cumulative center time (26.53 ± 6.46 s versus 24.44 ± 6.01 s) were also comparable between the two groups. In contrast, overexpression of *Fermt2* prevented several behavioral abnormalities induced by chronic stress. In CUMS+OE mice, TST immobility was 71.83 ± 16.47 s, significantly higher than in CUMS mice. Similarly, FST immobility was 118.00 ± 14.91 s, and OFT total distance was 4232.77 ± 237.21 cm; sucrose preference (79.62 ± 2.38%) and OFT cumulative center time (39.78 ± 7.89 s) were higher and longer, respectively, than in CUMS mice, but neither difference reached significance. Thus, *Fermt2* overexpression prevented the development of selected behavioral deficits induced by chronic stress.

We further examined astrocyte morphology (Fig. 3D-I). In both CUMS and CUMS+KD groups exposure to chronic stress resulted in atrophy of astrocytes when compared to Control group. Soma area fell from 64.06 ± 2.29 μm² in Control to 54.40 ± 1.18 μm² in CUMS and 57.67 ± 1.52 μm² in CUMS+KD, territorial domain contracted from 2395.39 ± 97.95 μm² to 1071.70 ± 112.41 μm² and 1062.29 ± 144.08 μm², total branch length shortened from 140.35 ± 6.30 μm to 109.14 ± 4.58 μm and 93.01 ± 5.93 μm, maximum number of Sholl intersections dropped in parallel, from 8.95 ± 0.41 to 6.90 ± 0.34 and 6.75 ± 0.40; and the leaflet volume fraction declined from 7.52 ± 0.44% to 5.77 ± 0.39% and 6.01 ± 0.56%. In contrast, in CUMS+OE chronic stress did not induce astrocytic structural atrophy: soma area was 63.29 ± 3.21 μm², territorial domain 2132.57 ± 142.94 μm², and total branch length 207.40 ± 11.53 μm, while the maximum number of Sholl intersections reached 10.10 ± 0.57 and leaflet volume fraction 8.79 ± 0.46%, indicating that the astrocytes preserved, and in some respects even elaborated, their arborization under stress.

Subsequently, we examined FERMT2 colocalization with astrocytic soma and branches in Control, CUMS, CUMS+KD, and CUMS+OE mice (Fig. 4A). FERMT2 fluorescence intensity was 2074.02 ± 97.29 in Control mice, 1737.67 ± 67.13 in CUMS mice, and 1530.06 ± 79.44 in CUMS+KD mice. In CUMS+OE mice, FERMT2 fluorescence intensity was much higher than in CUMS reaching 2336.85 ± 85.58. The FERMT2-associated surface area at the astrocytic soma was 362.20 ± 20.85 μm² in Control mice, 277.15 ± 17.46 μm² in CUMS mice, and 267.69 ± 19.35 μm² in CUMS+KD mice. CUMS+OE mice showed a soma-associated area of 351.40 ± 14.04 μm², significantly larger than in CUMS mice. At astrocytic branches, the FERMT2-associated surface area was 5174.80 ± 655.55 μm² in Control mice, 3483.25 ± 354.35 μm² in CUMS mice, and 2218.95 ± 249.81 μm² in CUMS+KD mice. In CUMS+OE mice a branch-associated area was 6145.95 ± 610.35 μm², significantly higher than in CUMS mice (Fig. 4B).

**Figure 3.**
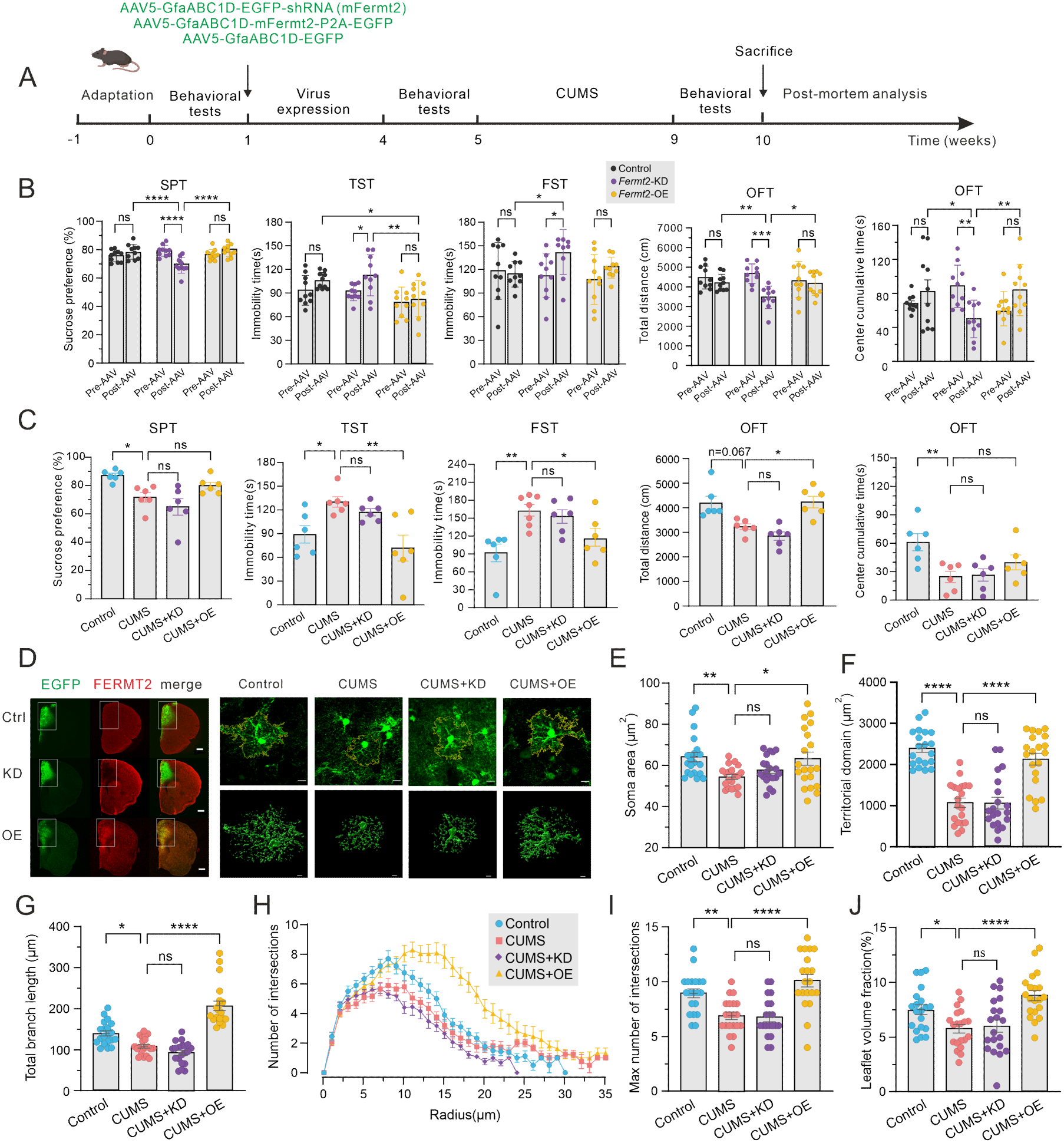
Astrocytic *Fermt2* knockdown or overexpression regulates depressive-like behaviors and astrocyte morphology under CUMS conditions. (A) Experimental timeline. (B) SPT, immobility time in the TST and FST, total distance and cumulative center time in the OFT before and after viral manipulation. Viral groups include Control, *Fermt2*-KD, and *Fermt2*-OE, where *Fermt2*-KD denotes *Fermt2* knockdown, and *Fermt2*-OE denotes *Fermt2* overexpression. (C) SPT, immobility time in the TST, immobility time in the FST, total distance in the OFT and cumulative center time in the OFT in Control and animals subjected to CUMS (D) Representative images showing the viral efficiency map (left) and EGFP-labeled mPFC astrocytes (2D images, upper panel, and 3D reconstructions, lower panel) in Control, CUMS, CUMS+OE, and CUMS+KD mice. (E) Soma area. (F) Territorial domain. (G) Total branch length. (H) Sholl analysis. (I) Maximum number of Sholl intersections. (J) Leaflet volume fraction. Data are presented as mean ± SEM. n=10 mice per group for the Pre-/Post-AAV behavioral tests; n=6 mice per group for the CUMS behavioral tests; n=20 cells from at least 3 mice per group for morphological analyses. A two-way ANOVA followed by multiple comparisons was used for the Pre-/Post-AAV behavioral panels. One-way ANOVA followed by Dunnett’s or Sidak multiple comparisons test was used for panels SPT, TST, FST, cumulative center time in the OFT, soma area, territorial domain, max number of intersections and volume fraction. The Kruskal-Wallis test followed by Dunn’s multiple comparisons test was used for panels total distance in the OFT and total branch length. Control, control mice; CUMS, chronic unpredictable mild stress; KD, *Fermt2* knockdown; OE, *Fermt2* overexpression. *P < 0.05, **P < 0.01, ***P < 0.001, ****P < 0.0001; ns, not significant.

**Figure 4.**
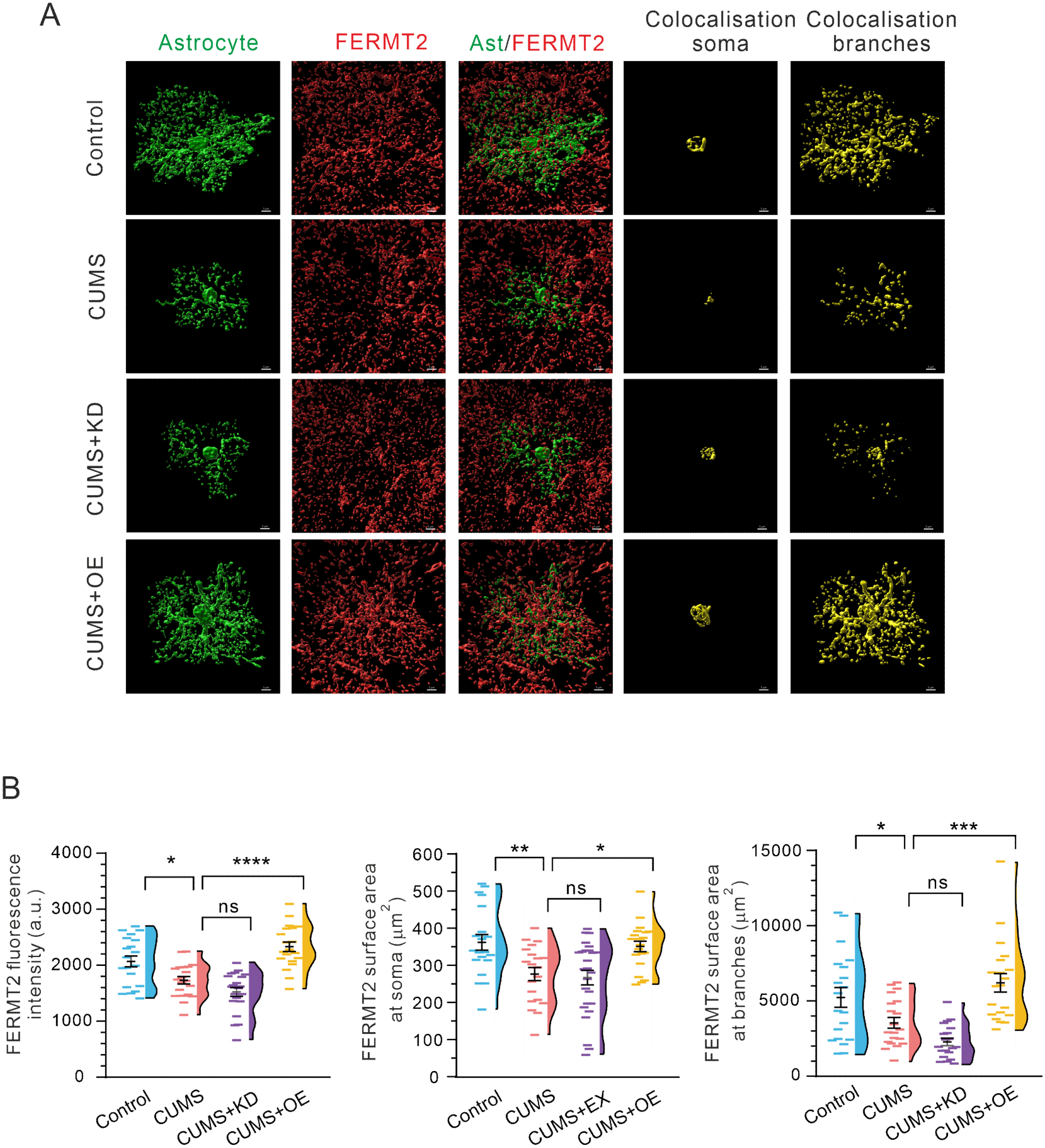
Astrocytic *Fermt2* overexpression restores mPFC astrocyte morphology under chronic stress. (A) Representative 3D reconstructed images showing EGFP-labeled astrocytes (green), FERMT2 immunofluorescence (red), merged signals, and the spatial colocalization of FERMT2 with astrocytic soma and branches (yellow) in Control, CUMS, CUMS+KD, and CUMS+OE mice. (B) Quantification of FERMT2 fluorescence intensity, quantification of FERMT2-associated surface area at the astrocytic soma, quantification of FERMT2-associated surface area at astrocytic branches. Data are presented as mean ± SEM. n=20-26 cells from at least 3 mice per group. One-way ANOVA followed by Sidak multiple comparisons test was used for fluorescence intensity. One-way ANOVA followed by Dunnett’s multiple comparisons test was used for FERMT2 surface at soma and branches. *P < 0.05, **P < 0.01, ***P < 0.001, ****P < 0.0001; ns, not significant.

**Figure 5.**
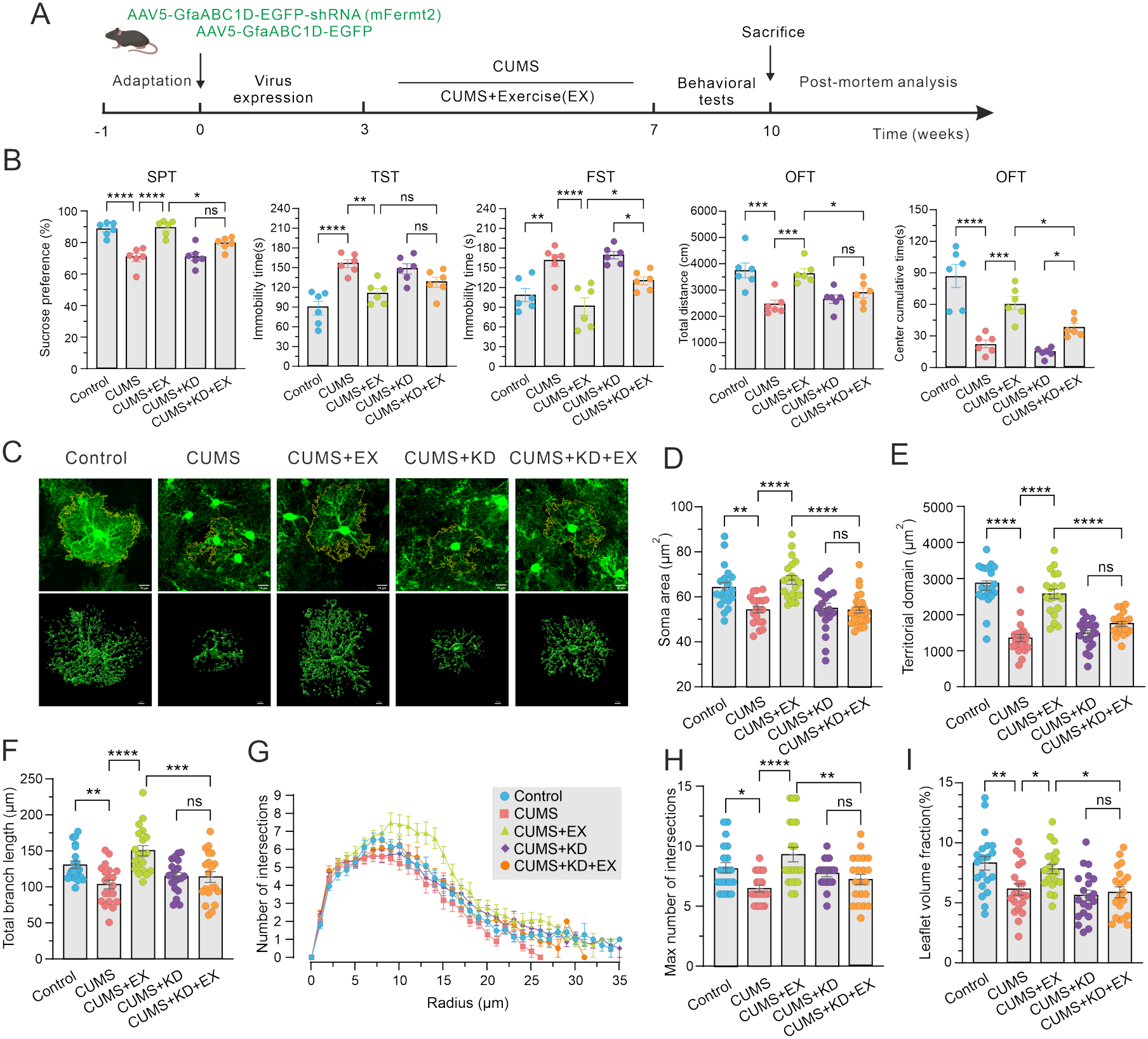
*Fermt2* knockdown attenuates the beneficial effects of running exercise on depressive-like behaviors and astrocyte morphology in CUMS mice. (A) Experimental timeline. (B) SPT, immobility time in the TST, immobility time in the FST, total distance in the OFT and cumulative center time in the OFT. (C) Representative images showing EGFP-labeled mPFC astrocytes (2D images, upper panel, and 3D reconstructions, lower panel) in Control, CUMS, CUMS+EX, CUMS+KD, and CUMS+KD+EX mice. (D) Soma area. (E) Territorial domain. (F) Total branch length. (G) Sholl analysis. (H) Maximum number of Sholl intersections. (I) Leaflet volume fraction. Data are presented as mean ± SEM. n=6 mice per group for behavioral tests; n=20-28 cells from at least 3 mice per group for morphological analyses. One-way ANOVA followed by Sidak multiple comparisons test was used for all quantitative panels (B-I). Control, control mice; CUMS, chronic unpredictable mild stress; EX, running exercise; KD, *Fermt2* knockdown. *P < 0.05, **P < 0.01, ***P < 0.001, ****P < 0.0001; ns, not significant.

Thus, in addition to colocalization with astrocytic branches, knockdown of *Fermt2* did not further reduce the stress-induced decrease in the fluorescence intensity of FERMT2 and colocalization with soma. Overexpression robustly restores the structural complexity of mPFC astrocytes under chronic stress.

### Astrocytic Fermt2 knockdown attenuates the protective effects of running on depressive-like behaviors and astrocytic morphology

To investigate whether astrocytic *Fermt2* contributes to the protective effects of running in the context of chronic stress we subjected mice which received astrocyte-targeted *Fermt2* shRNA to CUMS with or without running (Fig. 5A). As observed in previous experiments in this study, CUMS triggered depressive-like behavioral alterations, which were prevented by a concomitant running (Fig. 5B). The *Femrt2* knockdown, however largely ameliorated this protective effects. As shown in Fig. 5B, sucrose preference was 79.38 ± 1.64% in CUMS+KD+EX mice, significantly lower than the 89.47 ± 2.03% observed in CUMS+EX mice. FST immobility time was longer in CUMS+KD+EX mice, reaching 130.33 ± 5.98 s compared with 91.17 ± 13.24 s in CUMS+EX mice. OFT total distance decreased to 2890.23 ± 185.79 cm in CUMS+KD+EX mice compared with 3659.42 ± 164.43 cm in CUMS+EX mice, and cumulative center time fell from 61.61 ± 6.29 s to 37.97 ± 3.71 s. TST immobility, in contrast, was comparable between the two groups. Relative to CUMS+KD mice, CUMS+KD+EX mice still showed reduced FST immobility, with 169.33 ± 5.55 s in CUMS+KD mice, and increased cumulative center time, with 14.47 ± 1.88 s in CUMS+KD mice, whereas sucrose preference, total distance and TST immobility did not differ significantly. Thus, *Fermt2* knockdown reduced protective effects of running against chronic stress.

Morphological findings showed even more consistent pattern. Representative images and three-dimensional reconstructions revealed distinct morphological differences among experimental groups (Fig. 5C-I). Astrocytic soma area was smaller in CUMS+KD+EX mice, at 54.12 ± 1.29 μm² compared with 67.52 ± 1.96 μm² in CUMS+EX mice (Fig. 5D). Territorial domain again was smaller in CUMS+KD+EX mice (1740.19 ± 69.64 μm²) compared to 2575.42 ± 131.46 μm² in CUMS+EX mice (Fig. 5E). Total branch length was 113.71 ± 7.49 μm in CUMS+KD+EX mice compared with 150.05 ± 7.04 μm in CUMS+EX mice (Fig. 5F). Sholl analysis further showed that the radial profile of branch intersections in CUMS+KD+EX mice was shifted inward relative to CUMS+EX mice and remained close to that of CUMS+KD mice (Fig. 5G), whereas the maximum number of Sholl intersections was 7.24 ± 0.41 in CUMS+KD+EX mice compared with 9.30 ± 0.61 in CUMS+EX mice (Fig. 5H). Leaflet volume fraction was 5.88 ± 0.45% in CUMS+KD+EX mice, lower than the 7.82 ± 0.39% observed in CUMS+EX mice (Fig. 5I). In contrast, none of these principal morphological measures differed significantly between CUMS+KD+EX and CUMS+KD mice (Fig. 5D-I). These results indicate that *Fermt2* knockdown annulled the preventive power of running on pathological stress-induced astrocytic morphological plasticity.

Finally, we evaluated FERMT2 fluorescence intensity and its spatial colocalization with astrocytic soma and branches across the five groups (Fig. 6A). FERMT2 fluorescence intensity was 1754.25 ± 66.99 in Control mice, decreased to 1490.45 ± 118.23 in CUMS mice, and rose to 1881.50 ± 79.85 in CUMS+EX mice. The FERMT2-associated surface area at the soma was 346.55 ± 18.53 μm² in Control mice, decreased to 274.20 ± 13.30 μm² in CUMS mice, and was restored to 339.70 ± 11.01 μm² in CUMS+EX mice. The branch-associated area was 5350.65 ± 603.13 μm² in Control mice, decreased to 3574.00 ± 236.88 μm² in CUMS mice, and was partially recovered to 5012.95 ± 340.3 μm² in CUMS+EX mice. Running thus largely prevented stress-induced decrease of FERMT2 fluorescence intensity (Fig. 6B). Compared with CUMS+EX mice, CUMS+KD+EX mice showed lower FERMT2 fluorescence intensity, at 1400.62 ± 66.23, together with a reduced soma-associated area of 271.78 ± 20.65 μm² and a reduced branch-associated area of 3512.70 ± 160.84 μm². None of these three measures differed significantly between CUMS+KD+EX and CUMS+KD mice. Together, these data demonstrate that *Fermt2* knockdown suppresses the exercise-induced upregulation and structural colocalization of FERMT2 in mPFC astrocytes.

**Figure 6.**
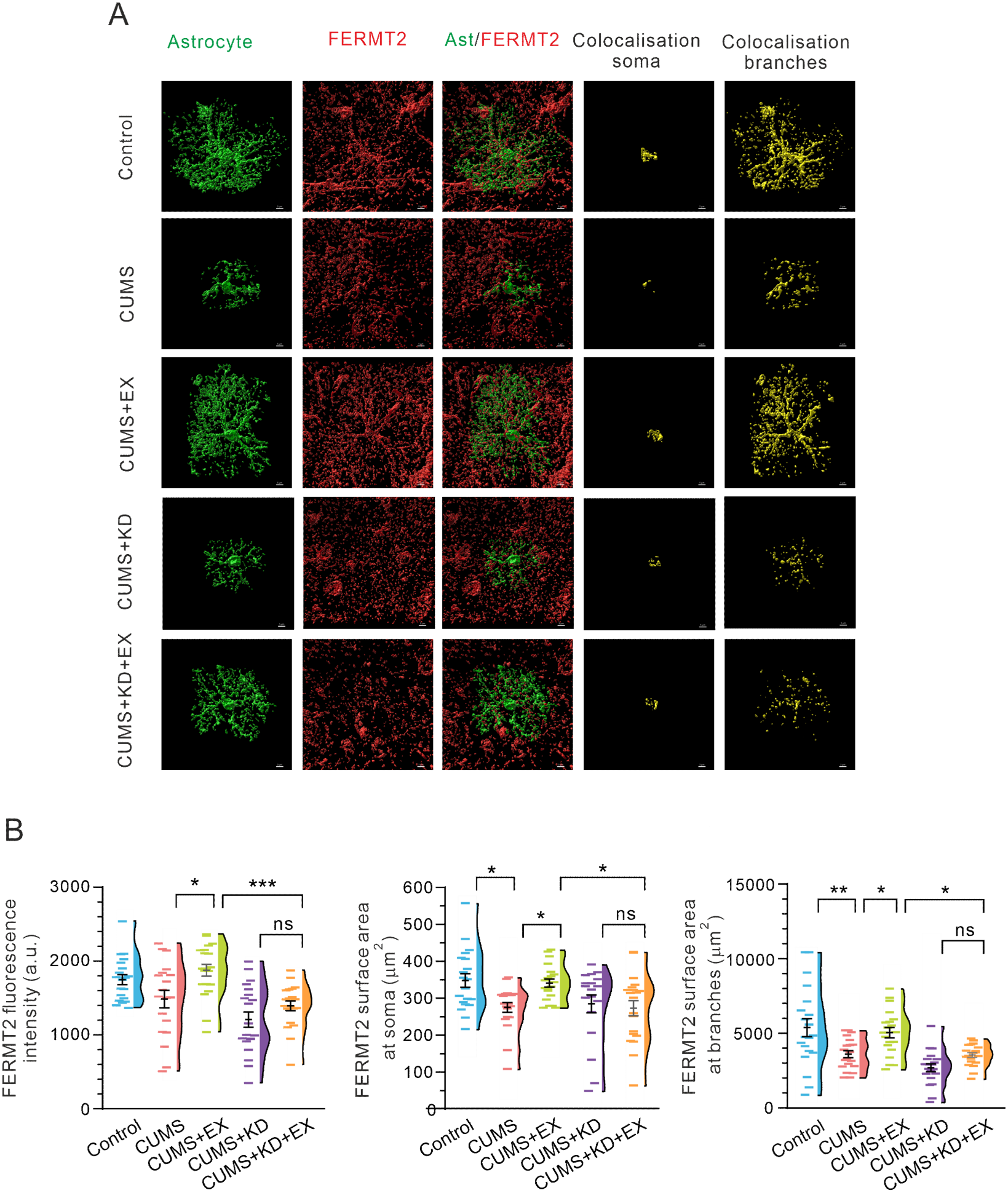
*Fermt2* knockdown attenuates running exercise-induced upregulation of FERMT2 at astrocytic soma and branches in CUMS mice. (A) Representative 3D reconstructed images showing EGFP-labeled astrocytes (green), FERMT2 immunofluorescence (red), merged signals, and the colocalization of FERMT2 with astrocytic soma and branches (yellow) in Control, CUMS, CUMS+EX, CUMS+KD, and CUMS+KD+EX mice. (B) Quantification of FERMT2 fluorescence intensity, quantification of FERMT2-associated surface area at the astrocytic soma, quantification of FERMT2-associated surface area at astrocytic branches. Data are presented as mean ± SEM. n=18-20 cells from at least 3 mice per group. One-way ANOVA followed by Sidak multiple comparisons test was used for fluorescence intensity and FERMT2 surface at branches. The Kruskal-Wallis test was used for FERMT2 surface at soma. *P < 0.05, **P < 0.01, ***P < 0.001, ****P < 0.0001; ns – not significant.

## Discussion

Our study confirmed previous findings which demonstrated that chronic stress leads to significant structural atrophy of astrocytes in the mPFC, manifested as reduction in soma area, territorial domain, total branch length, branch complexity, and leaflet volume fraction (Aten et al, 2023; Lin et al, 2023; Lin et al, 2026). These structural changes developed in parallel with depressive-like behaviors. We found that running during the period of chronic stress prevented both astrocytic atrophy and depressive phenotype. Furthermore we found that manipulations with astrocytic *Fermt2*, the protein involved in regulation of astrocytic morphological plasticity, modifies behavioral and morphological responses to chronic stress. Astrocyte-specific knockdown of *Fermt2* alone triggered depressive-like behaviors and prevented beneficial effects of running. Conversely, astrocyte-specific overexpression of *Fermt2* prevented, to some degree, chronic stress-induced depressive-like behaviors and fully precluded stress-induced atrophy of astrocytes in mPFC. These findings further support our previous observations of the primary role of astrocytic atrophy in the pathogenesis of stress-induced depression. Artificial decrease in expression of Ezrin (Lin et al, 2026) and FERMT2 (this study) involved in regulation of astrocytic morphology promote astrocytic atrophy, trigger depressive-like behaviors and increase susceptibility to stress; whereas overexpression of both proteins averts stress-induced astrocytic atrophy and behavioral deficits. Thus, stress-induced depression can be considered as a primary astrocytopathy, in which hormonal changes induced by stress evoke astrocytic atrophy, which translates to depressive behaviors.

How astrocytic atrophy contributes to pathogenesis of depression? Affective disorders originate from aberrant neurotransmission, which probably extends beyond a single neurotransmitter and may involve complex changes in glutamatergic, monoaminergic, GABAergic and purinergic pathways (Bartoli et al, 2020; Luscher et al, 2011; McIntyre & Jain, 2024; Moncrieff et al, 2023; Sanacora et al, 2012; Zhao et al, 2022). Astrocytes are intimately involved into maintenance and regulation of synaptic transmission through multiple pathways, clearing and catabolizing neurotransmitters, providing neurons with their precursors, and secreting neurotransmitters such as GABA and ATP/adenosine involved in tonic and presynaptic inhibition (Verkhratsky & Butt, 2023). Membranes of astrocytic leaflets, providing the bulk of synaptic coverage, are densely packed with numerous transporters responsible for movements of various neurotransmitters (glutamate, GABA, monoamines and adenosine) and their precursors (glutamine and L-serine) (Verkhratsky & Nedergaard, 2014; Verkhratsky & Rose, 2020). In addition, astrocytes express enzymes central for neurotransmitters metabolism, including glutamine synthesize, monoaminoxidase-B and adenosine kinase (Verkhratsky & Butt, 2023). All these transporters are localized in a close proximity to neuronal synaptic structures which allows precise spatio-temporal control over neurotransmitters dynamics in the synaptic cleft. Astrocytic atrophy results in the retraction of presynaptic leaflets (manifested by a decrease in astrocytic complexity and leaflet volume fraction), which disrupts the intimate relations with the multipartite synapse and translates into aberrant neurotransmission. Astrocytic atrophy and asthenia contribute to a wide range of diseases of cognition (Verkhratsky et al, 2023; Verkhratsky et al, 2026) as well as brain aging (Popov et al, 2023; Verkhratsky et al, 2021), and hence can be considered as fundamental element of astroglia pathophysiology. Restoration of astrocytic structure and function may prevent or modify pathological evolution as indeed we demonstrated in this study that both *Fermt2* overexpression and physical exercise boost astrocytic morphology and prevent stress-induced depression.

What are the molecular mechanisms controlling astrocytic structural plasticity in physiological and pathological contexts and stress in particular? Astrocytic morphological complexity and leaflet arborization are regulated by the plasmalemmal linker Ezrin and FERMT2 (Derouiche & Geiger, 2019; Endo et al, 2022). Our previous studies revealed the critical role of ezrin in defining the resilience to chronic stress through maintaining astrocytic structural complexity and leaflet synaptic coverage (Lin et al, 2026). Here we analyzed the association between FERMT*2* and stress-induced astrocyte morphological remodeling, physical exercise and depressive-like behaviors. First, we found that chronic stress decreases FERMT2 presence in astrocytes. Second, we demonstrated that astrocyte-specific *Fermt2* knockdown promotes, whereas *Fermt2* overexpression prevents stress-induced depression. The FERMT2 is involved in cell adhesion, migration, and cytoskeletal reorganization (Theodosiou et al, 2016). In podocytes, FERMT2 deficiency disrupts cortical actin organization, focal adhesions, and plasma membrane stability, leading to significant changes in cell morphology (Yasuda-Yamahara et al, 2018). Since podocytes and astrocytes have different biological functions and structural environments, these findings do not directly imply the existence of the same mechanism in astrocytes; however, they demonstrate that FERMT2 can influence cell shape through adhesion-related regulation at the membrane-cytoskeleton interface. This suggests a testable hypothesis that FERMT2 may regulate astrocyte processes through adhesion-related signaling and cytoskeletal stability. Our findings therefore indicate that FERMT2 may constitute a molecular bridge between cell adhesion, cytoskeletal organization, and astrocyte morphology. However, we did not directly examine integrin signaling, actin organization, or focal adhesion-related pathways; whether these mechanisms are at play in astrocytes remains to be elucidated.

How stress may be linked to FERMT2 expression? Analysis of glucocorticoid actions provides some clues. A systematic meta-analysis of glucocorticoid proteomic and transcriptomic responses found that *Fermt2* shows relatively consistent changes in expression across various datasets (Juszczak, 2026), suggesting that stress-related hormonal signaling may affect *Fermt2* expression and subsequent structural remodeling of astrocytes. This meta-analysis, however, did not confirm that glucocorticoids directly regulate *Fermt2* in astrocytes, nor did it determine whether this mechanism explains the stress-induced changes observed in this study. Targeted experiments are therefore needed to establish a direct link between glucocorticoid receptor signaling and *Fermt2* expression.

Astrocyte-specific knockdown of *Fermt2* alone instigates depressive-like behaviors however it does not exacerbate the stress-induced behavioral phenotype. One possible explanation is the floor effect: since chronic stress itself has already caused significant behavioral impairments, it is difficult to detect the additional effects resulting from *Fermt2* knockdown. However, the floor effect may not fully account for this result; other mechanisms, such as compensatory responses or overlap between several stress-related pathways may be involved. At the same time, *Fermt2* overexpression prevented behavioral and morphological indices triggered by chronic stress. The asymmetry between overexpression and knockdown outcomes may suggest that increasing FERMT2 is sufficient to promote structural adaptation, whereas further reduction of FERMT2 does not necessarily exacerbate the damage inflicted by CUMS.

We also confirmed previously documented protective effect of physical exercise against stress-induced behavioral changes, and revealed astrocytic morphological plasticity as an underlying mechanism. Physical exercise as well as enriched environment are known to boost astrocytic complexity and size (Augusto-Oliveira & Verkhratsky, 2021; Rodriguez et al, 2013; Saur et al, 2014; Tatsumi et al, 2016). Our experiments highlight the primary role of astrocytes in effects of running: knockdown of astrocytic *Fermt2* was sufficient to alleviate the beneficial effect of physical exercise on behavioral phenotype and astrocytic structure. Thus efficacy of running in preventing stress-induced depression directly depends on the astrocytic structural plasticity.

A major limitation of our study is that the morphological analysis of astrocytes was primarily confined to the levels of region, soma, branches, and branch complexity, without quantifying the multipartite synapse. It is also necessary to confirm whether astrocytic atrophy is accompanies with functional deficits, while preservation of astrocytic structure also protects their function. Combining astrocyte and synaptic imaging with electrophysiological recordings to monitor neural activity and synaptic transmission may link astrocytic deficits to changes in neural circuit function. At the molecular level, future studies should elucidate whether FERMT2 regulates astrocyte morphology through integrin-related signaling, actin cytoskeletal remodeling, or related adhesion pathways.

## Conclusion

In summary, our findings identify FERMT2 as a regulator of structural plasticity in mPFC astrocytes in response to chronic stress. Exposure of mice to CUMS regimen reduced astrocytic FERMT2 which leads to structural atrophy and depressive-like behaviors. Physical exercise prevented FERMT2 decrease, astrocytic atrophy and depressive phenotype. Astrocyte-specific knockdown of *Fermt2* alone led to depressive-like behaviors and alleviated beneficial effects of running. Conversely overexpression of *Fermt2* protected astrocytes from atrophy and mice from depression. Thus astrocytes play central role in pathogenesis of stress-induced depression, while targeting astrocytes opens a new avenue in designing novel therapeutic strategies to manage affective disorders.

## Acknowledgements

This work was supported by the Postdoctoral Fellowship Program and China Postdoctoral Science Foundation under Grant Number (BX2026380), National Natural Science Foundation of China (82505421), NSFC-RSF (82261138557), the Sichuan Science and Technology Program (2026NSFSC1857 and 2025YFHZ0121), China Postdoctoral Science Foundation (2026MD794591). A.V. was also supported by the 2023 Key Support Project of the Liaoning Provincial Department of Science and Technology to Support the High-Quality Development of China Medical University ([2023]61-7), CIBERNED (CB06/05/0076), a Spanish MICINN grant (PID2022-143020OB-I00), a Basque Government grant (IT1551-22), a Slovenian Research Agency grant (J4-60077), the Science and Technology Planning Project of Guangdong Province (2021B1212040006) and the Sanming Project of Medicine in Shenzhen (SZSM202411023; SZSM202411013).

## Author Contributions

S.L., A.V. and Y.T. conceived the study; X.Y.R., S.L. and A.V. designed the experiments; X.Y.R., G.C.Y., H.R., M.Y.W and J.G. performed the experiments; X.Y.R, S.L. and A.V. wrote the manuscript. W.J.R., P.I., Y.T., A.V. and S.L edited and revised the manuscript. All authors read and approved the final version of the paper.

## Conflict of Interest

All authors declare no conflict of interest.

## Notes

### Competing Interest Statement

The authors have declared no competing interest.

